# ETV6 loss-of-function alterations regulate IGF2BP1 expression and drive a pre-leukemic phenotype in pediatric B-ALL

**DOI:** 10.64898/2026.12.21.775739

**Authors:** Gunjan Sharma, Ruchi Bhardwaj, Ramani Shyam Kapuganti, Amit Kumar Jaiswal, Tiffany M Tran, Tasha Lin, Dinesh S. Rao, Jayanth Kumar Palanichamy

## Abstract

ETV6 is a transcription factor of the ETS family, is a transcriptional repressor. ETV6 gene disruptions occur across a range of cancers, acting variably as a proto-oncogene or tumor suppressor. Somatic mutations, including ETV6 deletions, have been described in multiple hematologic malignancies, and germline mutations confer a predisposition to acute lymphoblastic leukemia (ALL), particularly childhood B-ALL. Its exact role in B-ALL development is unclear. We found that loss-of-function ETV6 mutants de-repress IGF2BP1, overexpressed in ETV6::RUNX1-positive leukemia, and that complete loss of ETV6 primes the IGF2BP1 locus for de-repression through gain of H3K27 acetylation. A luciferase reporter with the ETV6 3′UTR showed increased activity after IGF2BP1 overexpression, indicating post-transcriptional regulation and a bidirectional relationship at transcriptional and post-transcriptional levels. We modelled the in vivo consequences of ETV6 mutations and their interaction with IGF2BP1 and ETV6::RUNX1 in a murine bone marrow transplant system. ETV6 mutants, particularly the ETS-domain mutant, promoted expansion of bone marrow progenitors and early B-cell precursors, splenomegaly, and clonal growth. Co-expression with IGF2BP1 or ETV6::RUNX1; endogenous Igf2bp1 expression was correspondingly elevated in vivo, consistent with the regulatory loop identified in vitro. Overall, our data indicate that ETV6 dysfunction combined with IGF2BP1 overexpression promotes pre-leukemic expansion.

**Key points:**

- Loss-of-function ETV6 mutants de-repress IGF2BP1 expression through epigenetic modification
- IGF2BP1 stabilizes ETV6 mRNA through its 3′UTR, establishing a reciprocal ETV6–IGF2BP1 regulatory circuit
- The ETV6–IGF2BP1 axis promotes proliferative transcriptional programs and lymphoid-biased hematopoiesis
- Disruption of this regulatory circuit drives a pre-leukemic state that predisposes to pediatric B-ALL

## Introduction

ETV6 encodes the ETS family transcriptional repressor ETS variant 6. (1) The ETV6 protein contains PNT and Linker domains, which are important for internal repressive activity and a highly conserved ETS DNA-binding domain shared by all ETS family proteins. (2) *Etv6* knockout results in embryonic lethality in mice (3) signifying its importance during embryonic development. ETV6 also plays an important role in hematopoietic stem cell (HSC) survival (2), megakaryocytic (2), erythroid (4) and B-cell development in which it regulates the expression of the transcription factor PAX5.(5) Chromosomal rearrangements involving *ETV6* are found across a range of malignancies, including Ewing sarcoma, a bone and soft-tissue tumor driven by *EWSR1*-family fusions, (6) and certain leukemias, such as the t(12;21) translocation, the most common cytogenetic subgroup in pediatric ALL, occurring in roughly 20-25% of cases. (7) This translocation generates an *ETV6*::*RUNX1* fusion protein(8) retaining the PNT (or SAM) domain of the *ETV6* and the DNA-binding domain of *RUNX1*. The DNA-binding ability of *ETV6* depends on its PNT domain (9), which, as an isolated fragment in vitro, can self-associate to form a head-to-tail polymer. Dimerisation caused by the PNT domain provides DNA-binding cooperativity between ETS members. (10) Monomeric ETV6, by contrast, binds a consensus ETS site with unusually low affinity owing to a C-terminal inhibitory domain (CID) that attenuates DNA binding by ∼10-fold (10). ETV6 recruits co-repressors through both its PNT and ETS domains.(11–14)

Both somatic and germline mutations, including deletions in *ETV6,* have been described across hematologic malignancies (15), with a predisposition to ALL, particularly childhood B-ALL. (16) Mutations in the PNT and ETS domains exhibit dominant-negative activity against wild-type ETV6-mediated repression, similar to truncated ETV6 forms. (17–20) This implies that pathogenic ETV6 mutants interfere with the non-mutated allele, which is a mechanism thought to involve cytoplasmic sequestration of the wild-type protein.(17,19,20)

A recent study identified 31 exonic variants in 35 ALL patients, representing ∼1% of a childhood ALL cohort. Children with germline ETV6 variants were significantly older and enriched for hyperdiploid karyotype. (17) Another study also reported a new subgroup of B-ALL, known as the ‘*ETV6::RUNX1*-like’ leukemia. This classification was based on RNA-sequencing data analysis that showed clustering of this subset with *ETV6::RUNX1*-positive cases, despite not having the presence of the fusion gene, but rather aberrations in the *ETV6* gene. (20–22) Reports of germline *ETV6* variants with substantial familial clustering of hematological malignancies further support *ETV6* as a genetic determinant of ALL susceptibility (17). With the exception of P214L, germline mutations cluster within the highly conserved ETS domain (23).

We previously identified a functional synergy between Insulin-like Growth Factor 2 mRNA-Binding Protein 1 (IGF2BP1) and ETV6::RUNX1 in promoting oncogenic signaling in B-ALL.(24) IGF2BP1 is an oncofetal RNA-binding protein that regulates the stability, localization, and translation of target mRNAs, with aberrant expression implicated in several malignancies. In leukemia, it promotes proliferation and survival through post-transcriptional regulation of oncogenic transcripts (25). Whether IGF2BP1 also regulates wild-type ETV6, or contributes to the pathogenic consequences of ETV6 loss or mutation, has not been examined.

In this study, we report a previously unrecognized interplay between ETV6 and IGF2BP1. We show that ETV6 loss-of-function mutants de-repress IGF2BP1, whereas complete ETV6 loss is associated with increased H3K27 acetylation at the IGF2BP1 locus. Together with evidence that IGF2BP1 regulates the ETV6 3′UTR, these findings support a bidirectional regulatory relationship between the two. We further model the in vivo consequences of ETV6 alterations, and their interaction with IGF2BP1, in a murine bone marrow transplant system, identifying a pre-leukemic expansion phenotype consistent with the known predisposition of ETV6 alterations to B-ALL.

## Methods

### Cell Culture

The human cell line HEK 293T (*ATCC*® *CRL3216*™) was maintained in D10 media: DMEM (Dulbecco’s Modified Eagle’s Medium, Gibco), supplemented with 10% (v/v) FCS (fetal calf serum, Gibco), 2 mM L-Glutamine (Gibco) and Pen-Strep (Thermo) 10μg/ml and 5% CO2 at 37°C. The other human cell lines, Reh (*ATCC* CRL-8286), NALM6 (ATCC® CRL-3273™), were maintained in N10 media: RPMI-1640 (Rosewell Park Memorial Institute, Himedia) supplemented with 10% (v/v) FCS (fetal calf serum, Gibco), 2 mM L-Glutamine (Gibco) and Pen-Strep (Thermo) 10μg/ml and 5% CO2 at 37 °C. The murine pre-B-ALL cell line 7OZ/3 (*ATCC*^®^ TIB-158^™^) was maintained in a modified N10 media, C10 with the additional components: 1X Non-Essential amino acids (Gibco), 1 mM Sodium Pyruvate (Gibco), 10 mM HEPES (Gibco) and 0.05 mM 2-Mercaptoethanol (Gibco). All culture work was performed under aseptic conditions in an ultra-clean tissue culture hood with horizontal laminar flow. The cells were cultured in 10 cm² sterile culture plates, T25 cm², T75 cm² canted neck, vented cap tissue culture flasks, or 6-well/24-well plates, as per the experimental condition or requirement.

### RNA Isolation

For every 1 mL TRIzol sample, 200 µL of chloroform was added and mixed vigorously for 10 seconds, followed by a 15-minute incubation at room temperature. After incubation, the samples were centrifuged at 12000 g for 15 minutes at 4 °C to allow the layers to separate. After centrifugation, the samples were carefully removed, and the upper aqueous layer was collected without disturbing the interface into a fresh tube. To the separated sample, 0.5 ml of isopropanol (Thermo) was added and incubated for 10 min at room temperature. After incubation, the samples were centrifuged at 12000 g for 10 minutes at 4° C to precipitate the RNA. The supernatant was discarded, and the precipitated RNA was washed with 70% ethanol (Thermo) at 7500 g for 10 min. The supernatant was discarded, and the pellet was air-dried to remove residual ethanol. It was then dissolved in nuclease-free water (Qiagen) and stored at −80 °C until further use.

### Quantification of RNA and cDNA preparation

The quantity of RNA was measured by a NanoDrop spectrophotometer (Thermo Scientific, USA). cDNA was prepared using 500 ng-1000 ng of RNA using RevertAid Reverse Transcriptase (Thermo Fisher) 10 U/µl, Random Decamers 5 µM/reaction (Sigma) and Ribolock (Thermo Fisher) 1 U/µl with 500-1000 ng of RNA.

### Real-time PCR

Real time PCR (qPCR) was done (35 cycles, 95° C for 15 seconds, 60° C for 15 seconds, 72° C for 30 seconds) (Invitrogen) using specific primers for *IGF2BP1* and *ETV6* with Syto9 while for the other genes, TB Green Premix Ex II from Takara (35 cycles, 95° C for 5 seconds, 60° C for 30 seconds) (Table S1) was used. The qPCR reactions were done in technical triplicate for all genes. The expression was normalized using housekeeping genes *RNA Polymerase II* and *PPIA* for mammalian cell lines and m*GAPDH* and m*L32* for the murine cell line*. The* ΔΔCt method was used to compare the gene expression.(26)

### Statistical Analysis

All experiments were done in triplicate. Relative expressions were compared between different groups using the Mann-Whitney (two groups) or Kruskal-Wallis (more than two groups) statistical tests, as applicable, with GraphPad Prism software version 5. A p-value of <0.05 was considered to be significant.

### Cloning

The CDS regions of *IGF2BP1* (from cDNA of Reh) and *ETV6* (from cDNA of healthy control) were amplified using Hot-Start KOD DNA Polymerase (Merck) as per the manufacturer’s protocol. The mutants were generated from the wild-type (WT) ETV6 CDS using primers targeting a specific base, and the full-length ETS and PNT mutants were amplified using overlap PCR. The amplified fragments were gel-extracted using the Qiagen DNA Gel Extraction kit according to the manufacturer’s protocol. The purified products of *ETV6, ETV6* ETS mutant, ETV6 PNT mutant and *IGF2BP1* were ligated in MSCV-IRES-GFP (MIG) and MSCV-IRES-mCherry (MICH) (bicistronic, retroviral, murine overexpression vectors having GFP and mCherry as a fluorescent marker, respectively) after digestion with the BglII (BamHI in case of *IGF2BP1*) and EcoRI. The ligated mixture was transformed into Stbl3 *E. coli* competent cells for the selection of the positive clones using Ampicillin. The sequence verified positive clones were used for further experiments.

### Bone Marrow Transplant Experiment

All mouse experimental procedures were conducted with the approval of the UCLA Chancellor’s Animal Research Committee (ARC). 8-week-old CD45.2+ donor C57BL/6J female mice were used to harvest and spin infect the bone marrow as previously described.(27) CDS of IGF2BP1 and ETV6-RUNX1 were cloned in MSCV-IRES-mCherry (MICH) retroviral vector and ΔETS/ΔPNT mutants were cloned in retroviral vector MSCV-IRES-GFP as mentioned previously. MIG/MICH-IGF2BP1 and MICH/MIG-ETV6 ΔETS/ΔPNT CDS were co-transfected with the packaging vector pCL-Eco into HEK-293T cells using Lipofectamine 3000 (Invitrogen). Briefly, supernatants containing retroviruses generated from HEK-293T cells were collected and filtered (using a 0.45 μm syringe filter) at 36 hours and 48 hours post-transfection, and then stored at 4°C. The harvested bone marrow cells, plated on the previous day in a 6-well plate in cytokine-rich media, were subjected to spin infection at 30 ℃ for 90 mins in the presence of polybrene for 3 days with each of the retroviruses:

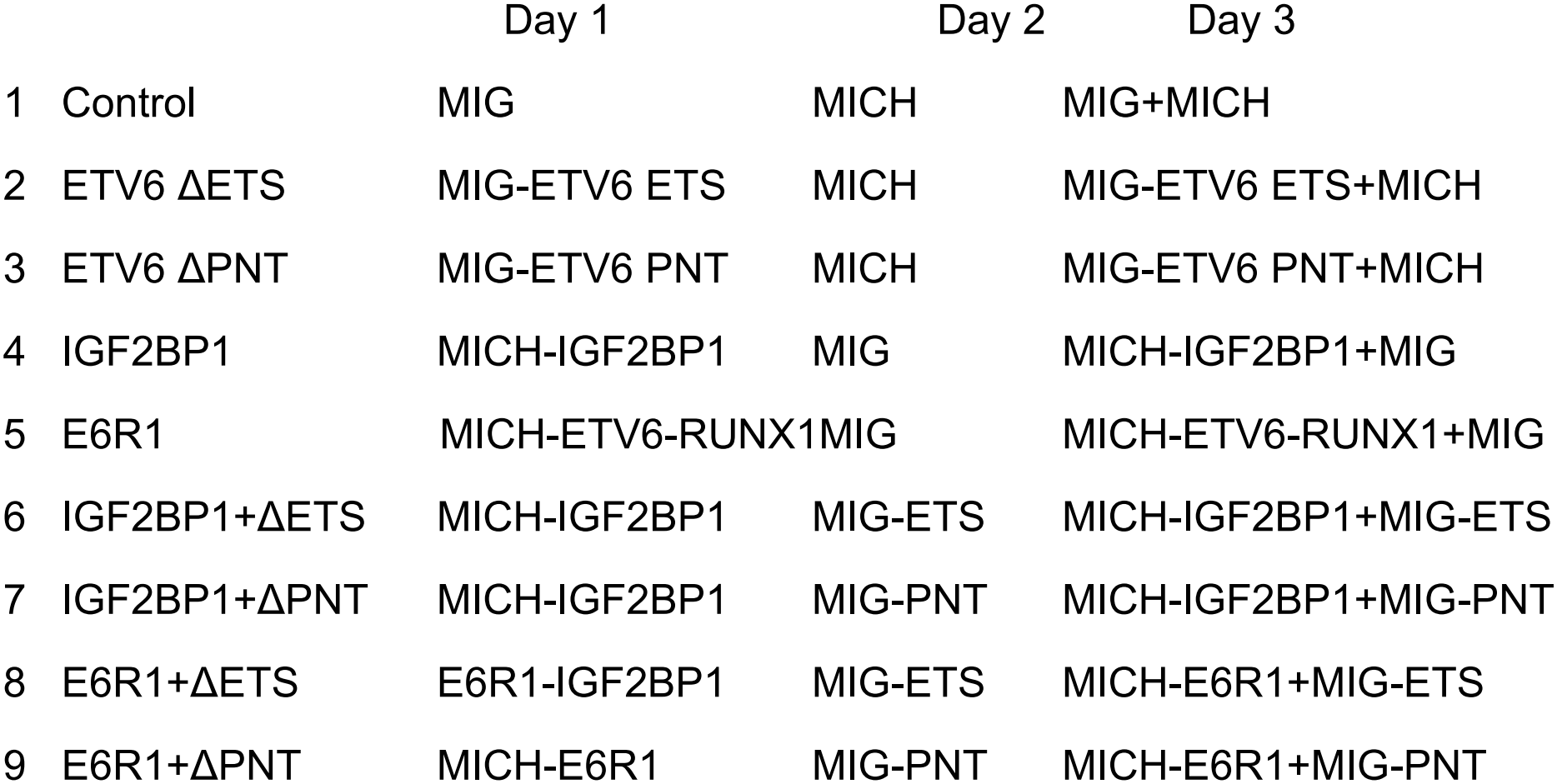

The transduction efficiency was determined by flow cytometry and fluorescence microscopy, based on the percentage of GFP- and mCherry-positive cells. Flow cytometry was performed at the UCLA JCCC and at the Broad Stem Cell Research Flow Core. Analysis was performed using FlowJo software.

Eight-week-old CD45.1+ recipient female mice were lethally irradiated and retro-orbitally injected with the transduced donor BM 6 hours after irradiation. Eight mice were used per group.

### Flow cytometry

BM, thymus, liver, and spleen were collected from the mice at 16 weeks after transplant. Single-cell suspensions were lysed in red blood cell lysis buffer. Fluorochrome-conjugated antibodies were used for staining. The list of markers and antibodies used is provided in Tables S2 and S3. For intracellular staining, after initial staining with surface marker antibodies and fixation with 1% paraformaldehyde (PFA), cells were incubated with antibodies against intracellular antigens, such as Ki-67, in 1% Triton-containing MACS buffer. After 30 minutes of staining at 4°C, cells were washed twice with PBS and fixed with 1% PFA. Flow cytometry was performed at the UCLA JCCC and at the Broad Stem Cell Research Flow Core. Analysis was performed using FlowJo software.

### Histopathology

Fixation and sectioning have been described previously (27). Analysis was performed by a board-certified hematopathologist, D.S. Rao.

### Luciferase assay

Primers were designed to encompass the first 600 bp region of the ETV6 3’ UTR. These fragments were cloned downstream of firefly luciferase in the pMirGlo vector between the NheI and XhoI sites. 50,000 cells/well of a 24-well plate were seeded for the experiment in triplicate. HEK 293T cells were transfected with the pMirGlo 3′UTR, with/without the MIG empty vector, and the MICH-hIGF2BP1 overexpression vector at a 1:10 ratio (50:500 ng). Co-transfections were performed with Lipofectamine 3000 (Invitrogen) as per the manufacturer’s instructions. Cells were lysed after 24 hours, and substrate was added. Luminescence was then measured using a GloMax-Multi Jr (Promega). The ratio of Firefly to Renilla luciferase (control) activity was calculated for all samples. The hIGF2BP1/MIG luminescence for the pMirGlo empty vector was used as a normalization control.

### CRISPR/Cas9 KO

For CRISPR–Cas9–mediated targeting, guide RNAs were designed using the Zhang lab website (http://crispr.mit.edu/) and cloned into the LentiCRISPR vector (28). The 3rd generation 3-plasmid system for lentiviral particle production was used. pLKO1.5-tRFP vector having the different guides cloned against ETV6 as well as NT control were co-transfected with packaging vectors PsPax2, pMD2.G into HEK-293T cells using Lipofectamine 3000 (Invitrogen). Briefly, supernatants containing lentiviruses generated from HEK-293T cells were collected and filtered (0.45μM syringe filter) at 36 and 48 h post-transfection and stored at 4 ℃. NALM6-Cas9 cells were spin-infected at 30°C for 90 minutes in the presence of polybrene. The transduction efficiency was determined by flow cytometry and fluorescence microscopy, based on the percentage of RFP-positive cells.

### Western Blotting

Cells were lysed in RIPA buffer (Thermo Scientific) supplemented with Halt Protease and Phosphatase Inhibitor Cocktail (Thermo Scientific). Equal amounts of protein lysate (as quantified by using bicinchoninic acid protein assay, BCA [Thermo Scientific]) were electrophoresed on a 5%–12% SDS-PAGE and electroblotted onto a nitrocellulose membrane. Antibodies used were IGF2BP1 rabbit polyclonal (RN077, MBL, Japan), ETV6 rabbit polyclonal (PA5-90606, Invitrogen), vinculin mouse polyclonal (sc-25336) and β-actin (catalogue AC15, Sigma-Aldrich) mouse monoclonal. Secondary HRP-conjugated antibodies (Santa Cruz Biotechnology, Inc.) and the SuperSignal West Pico kit (Pierce Biotechnology) were used for enhanced chemiluminescence detection.

### RNA Sequencing Data Processing, Differential Expression Analysis and Analysis of IGF2BP1-targets

Purified RNA obtained from the different ETV6 KO NALM6 Cas9 clones, as well as NT (non-targeting control), was converted to single-stranded libraries and sequenced on the Illumina HiSeq 3000 platform. All sequencing was performed at the Technology Centre for Genomics & Bioinformatics (TCGB). High-throughput RNA sequencing data were generated by the Illumina HiSeq 3000 and correspond to approximately 30–50 million reads per sample. Raw RNA sequencing reads were aligned to the human reference genome (GRCh38) using the STAR aligner (29). Gene-level read counts were generated using featureCounts from the Subread package. Downstream analyses were performed in R (version 4.5.2). Differential expression analysis was performed using the DESeq2 package. Differentially expressed genes (DEGs) were identified using an adjusted p-value threshold of 0.05. Log2 fold changes were shrunk using the apeglm method to improve effect-size estimation and visualization. Volcano plots were generated using the EnhancedVolcano package, while other visualizations were produced using ggplot2 and related R packages. Gene Set Enrichment Analysis (GSEA) was performed using the clusterProfiler package on log2 fold-change-based ranking of the genes. Hallmark gene sets were obtained from the Molecular Signatures Database (MSigDB), and pathways with an adjusted p-value below 0.20 were considered significantly enriched.

Previously reported IGF2BP1 RNA immunoprecipitation (RIP) targets were obtained from Sharma *et al.* (2023).(24) To assess the relationship between ETV6-regulated genes and IGF2BP1-bound transcripts, RIP targets were intersected with differentially expressed genes identified following ETV6 knockout. Enrichment of IGF2BP1-bound transcripts among genes induced by ETV6 loss was evaluated using GSEA with IGF2BP1 RIP targets supplied as a custom gene set. To compare transcriptional changes induced by ETV6 and IGF2BP1 perturbation, differential expression results from ETV6 knockout and a previously generated IGF2BP1 knockout dataset(24) were merged based on gene symbols. Genes significant in both datasets (adjusted p-value < 0.05) were classified into quadrants according to the direction of their log2 fold-change values. Enrichment of IGF2BP1 RIP targets within each quadrant was assessed using Fisher’s exact test, and p-values were adjusted for multiple testing using the Benjamini-Hochberg method. Network visualization of pathway-associated RIP targets was performed using ggraph and tidygraph.

### Protein Structure Prediction and Structural Analysis

Protein structure predictions were performed using ColabFold, an accelerated implementation of AlphaFold2 (30,31). Amino acid sequences corresponding to wild-type and mutant variants were provided in FASTA format. Predictions were generated using the default parameters unless otherwise specified. Multiple sequence alignments (MSAs) were generated using MMseqs2 within ColabFold. The three-dimensional structure of human ETV6 (UniProt: P41212) was obtained from the AlphaFold Protein Structure Database. To assess the structural consequences of point mutations, individual mutant sequence harboring P214L and R399S substitutions was generated and subjected to structure prediction using ColabFold (AlphaFold2-based implementation) under default parameters. Five ranked structural models were obtained for the mutant, and the top-ranked model (rank_001), corresponding to the highest predicted local distance difference test (pLDDT) confidence, was used for downstream structural analyses. Predicted structures were downloaded in PDB format for further visualization and analysis using PyMOL (*Schrodinger, LLC. The PyMOL Molecular Graphics System, Version 1.8. 2015*). Wild-type and mutant structures were color-coded to facilitate visual comparison following superposition. Mutation sites were highlighted using stick representations and annotated by residue number. All structural analyses were performed under consistent alignment and visualization parameters to ensure comparability across wild-type and mutant models. All structural images were rendered in PyMOL using ray tracing with enhanced visualization settings (black background, optimized lighting, and high-resolution rendering). Figures were exported at high resolution for publication-quality output.

## Results

### 1. Elucidation of role of ETV6 in the regulation of IGF2BP1 expression

We and others had earlier reported *ETV6::RUNX1*, the oncogenic fusion transcript, as a target of IGF2BP1.(24,32) To confirm that the *ETV6* transcript itself is a target of IGF2BP1, we cloned the initial 660 bp of the *ETV6* 3’ UTR downstream of firefly luciferase. Co-transfection with IGF2BP1 significantly increased luciferase activity, indicating that IGF2BP1 binds the *ETV6* 3’-UTR and enhances transcript stability (Fig. 1A).

**Fig. 1:**
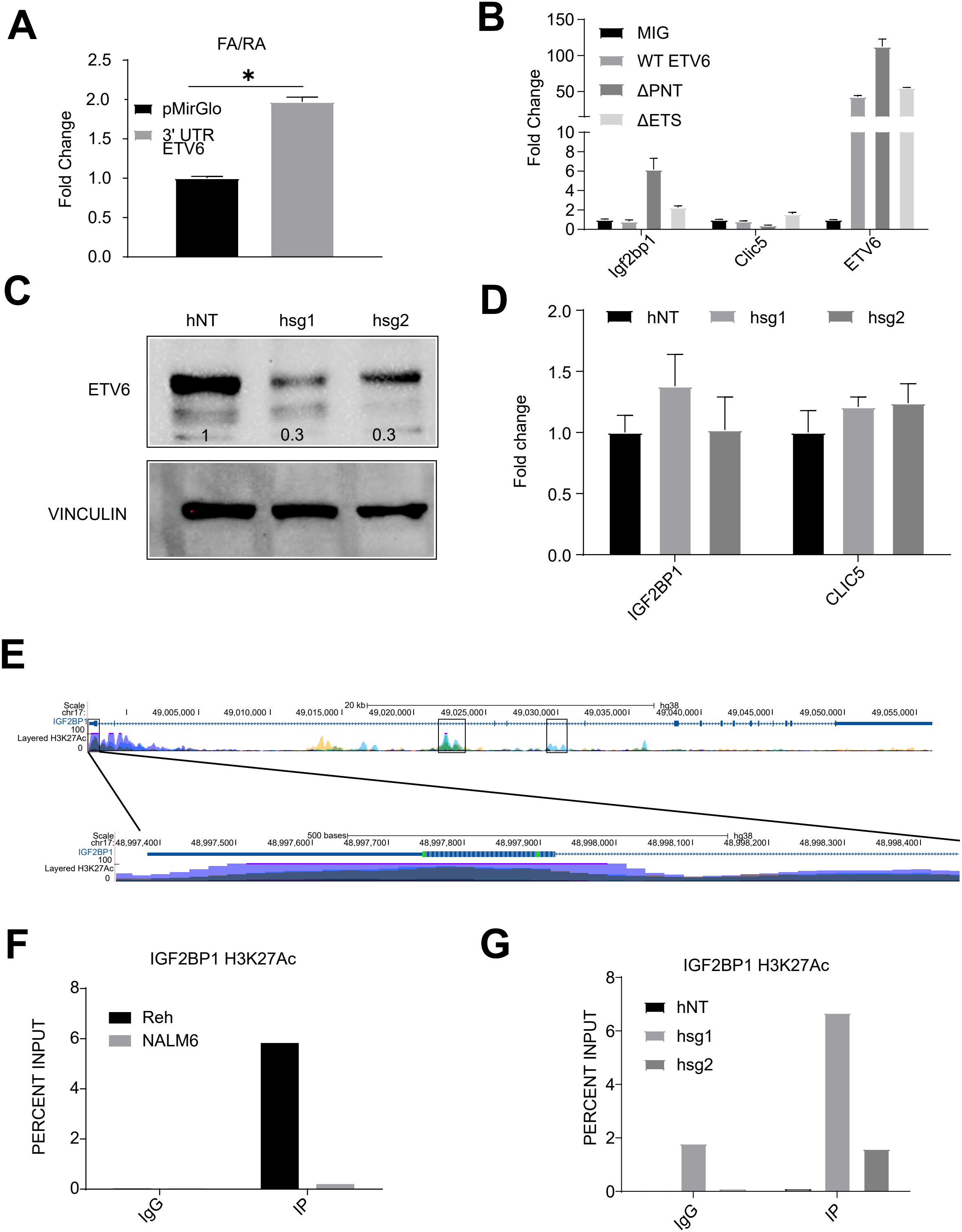
Effect of ETV6 knockout on IGF2BP1 expression. A) Dual luciferase assay in 293T cells reveals stabilization of the ETV6 3’ UTR by IGF2BP1. B) RT-qPCR for *Igf2bp1*, *Clic5* and *ETV6* after overexpression of empty vector, WT, ΔETS and ΔPNT mutants of ETV6 in 7OZ/3 murine B-ALL cell line. C) Western blot depicting the decrease in ETV6 protein levels after CRISPR/Cas9-mediated genetic perturbation in a human B-ALL cell line, NALM6, using two sgRNAs. D) RT-qPCR for *IGF2BP1* and *CLIC5* after ETV6 depletion. E) UCSC Genome Browser snapshot depicting the presence of H3K27Ac marks on exon 1 of the IGF2BP1 coding region. F) ChIP for H3K27Ac followed by RT-qPCR for the exon 1 of IGF2BP1 in Reh and NALM6 cell lines. G) ChIP for H3K27Ac followed by RT-qPCR for the exon 1 of IGF2BP1 in ETV6 WT (NT) and depleted (hsg1, hsg2) NALM6 cell lines.

We next overexpressed human WT ETV6 in the murine pre-B-ALL cell line 7OZ/3 to assess its effect on *Igf2bp1* expression. ETV6 overexpression did not significantly repress endogenous *Igf2bp1* or *Clic5* (a known ETV6 target) (33), likely reflecting a lack of additional repression on the already-low basal expression of both genes in this murine cell line (Fig. 1B).

We then examined two ETV6 mutations for their effect on *Igf2bp1* expression: R399S, located in the DNA-binding (ETS) domain, and P214L, a germline mutation in the central linker region. These are hereafter referred to as the ΔETS and ΔPNT mutants, respectively, reflecting the domain each mutation primarily disrupts (Fig. S1A). Published, curated human data indicate that both mutations impair repression of ETV6 target-promoter reporters and are associated with reduced nuclear localization/cytoplasmic mislocalization.(34)

PolyPhen-2 predictions were more variable for ΔPNT, which was classified as possibly damaging by HumDiv but ranging from benign to possibly damaging by HumVar, suggesting a modest or context-dependent functional impact. ΔETS was consistently predicted probably damaging by both models, consistent with a strong deleterious effect at its position within the ETS DNA-binding domain (Fig. S1B). In silico structural modelling of wild-type versus mutant ETV6 showed substantial overlap between the two, indicating no gross change in global fold. However, localized changes were observed only at the site of substitution, suggesting the functional consequences of each mutation likely arise from altered local interactions rather than large-scale structural disruption (Fig. S1C).

To test this experimentally, we overexpressed both mutants in the murine B-ALL cell line 7OZ/3 and observed increased *Igf2bp1* expression at both the mRNA (Fig. 1B) and protein (Fig. S1D) levels. *Clic5* expression increased only with the ΔETS mutant, not with ΔPNT, suggesting that loss of ETV6-mediated repression may differentially affect downstream targets depending on which domain is disrupted (Fig. 1B).

### 2. Effect of *ETV6* knockout on the epigenetic modification of IGF2BP1’s promoter

To examine the effects of ETV6 loss, we generated knockouts in the NALM6-Cas9 cell line using two independent sgRNAs (hsg1, hsg2) (Fig. 1C). Unexpectedly, knockout did not increase *IGF2BP1* transcript levels by real-time PCR (Fig. 1D). Since ETV6 is known to interact with several transcriptional co-repressors, we hypothesized that epigenetic changes at the *IGF2BP1* locus might precede, or occur independently of, a measurable transcriptional increase.

We performed H3K27Ac chromatin immunoprecipitation in ETV6 knockout (hsg1, hsg2) and non-targeting control cells to assess enrichment across the *IGF2BP1* locus. Guided by H3K27Ac signal in the ENCODE Genome Browser (hg38), we designed primers against three regions spanning Exon 1, Intron 2, and Intron 4 of *IGF2BP1* (Fig. 1E). Following pull-down, real-time PCR showed significant enrichment specifically at Exon 1 in both ETV6 KO lines relative to non-targeting controls, at a level comparable to H3K27Ac enrichment in Reh cells which express high endogenous IGF2BP1 and no endogenous ETV6 (Fig. 1F-G). The increased H3K27Ac enrichment at the *IGF2BP1* promoter following ETV6 loss suggests that ETV6 contributes to maintaining a repressive chromatin state at this locus; whether this reflects direct ETV6 occupancy at the site or an indirect effect on local chromatin state remains unknown.

To gain broader insight into the ETV6-dependent regulatory network, we performed RNA sequencing on ETV6 knockout and non-targeting control cells. Differential expression analysis identified ∼3200 significantly upregulated genes (LFC > 0, adjusted p < 0.05) and ∼2460 significantly downregulated genes (LFC < 0, adjusted p < 0.05) in ETV6 KO cells relative to controls (Fig. 2A). Hallmark GSEA(35) showed activation of MYC targets, G2M checkpoint, E2F targets, and mitotic spindle assembly pathways, together with suppression of apoptosis, in ETV6 KO cells, consistent with a pro-proliferative, pro-oncogenic transcriptional state (Fig. 2B). To relate this to IGF2BP1, we compared log2 fold-change concordance between our ETV6 KO and a previously generated IGF2BP1 KO dataset(24), identifying 640 common protein-coding genes significantly dysregulated in both datasets, of which 289 were known IGF2BP1 targets.(24) IGF2BP1 RIP targets were significantly enriched among genes upregulated following ETV6 loss overrepresented in both the Up-Up (OR = 2.44, FDR = 7.1 × 10⁻⁷) and Up-Down (OR = 1.74, FDR = 3.4 × 10⁻³) quadrants, and depleted among genes downregulated after ETV6 loss (Fig. 2C). Consistent with this, GSEA using previously reported IGF2BP1 RIP targets as a custom gene set showed significant enrichment among genes induced by ETV6 loss (Fig. 2D), including genes linked to MYC, E2F, and G2M checkpoint pathways such as *CCNA2*, *MKI67*, *CDKN3*, *TMPO*, *NOLC1*, and *TRA2B* (Fig. 2E). This suggests that ETV6 loss is associated with induction of a subset of IGF2BP1-bound transcripts linked to proliferative programs.

**Fig. 2:**
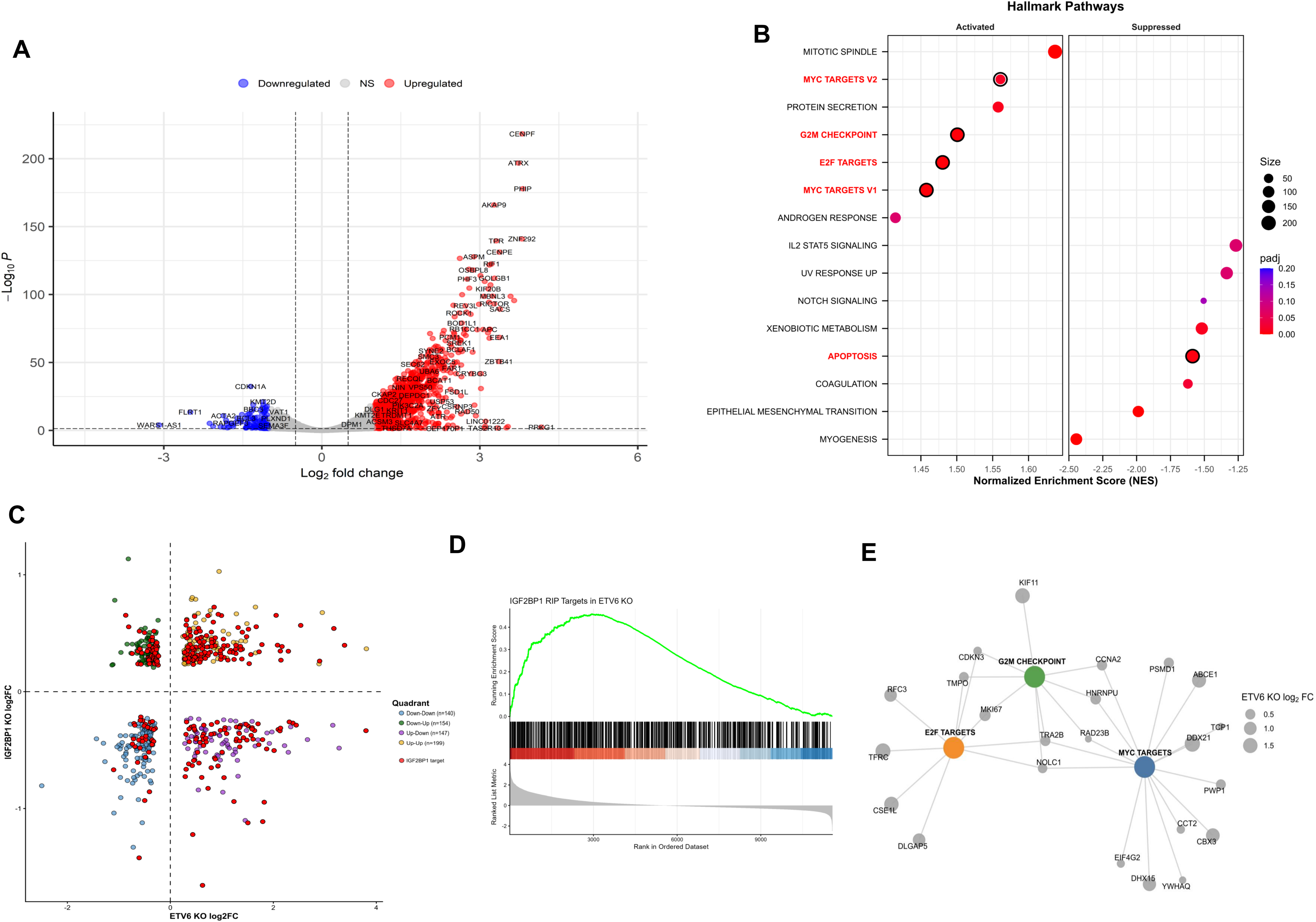
Transcriptional changes after ETV6 loss and its relationship with IGF2BP1-bound transcripts. A) Volcano plot showing differential gene expression following ETV6 knockout relative to non-targeting (NT) control cells. Significantly upregulated genes are shown in red and significantly downregulated genes in blue (adjusted *p* < 0.05). B) Hallmark Gene Set Enrichment Analysis (GSEA) of genes ranked by log2 fold change following ETV6 knockout. C) Comparison of transcriptional changes following ETV6 knockout and IGF2BP1 knockout. Genes significantly dysregulated in either dataset were classified according to the direction of change in both perturbations: Up-Up, Up-Down, Down-Up, and Down-Down. IGF2BP1 RIP targets identified by Sharma *et al.* (2023) are highlighted in red. Numbers indicate the total genes within each quadrant. D) Gene Set Enrichment Analysis using previously reported IGF2BP1 RIP targets as a custom gene set. Genes were ranked according to log2 fold change following ETV6 knockout. The positive enrichment score indicates preferential accumulation of IGF2BP1-bound transcripts among genes upregulated following ETV6 loss. E) Network representation of ETV6-induced IGF2BP1 RIP targets associated with Hallmark MYC Targets, E2F Targets, and G2M Checkpoint pathways. Colored nodes represent Hallmark pathways, whereas grey nodes represent genes. Gene node size is proportional to the magnitude of log2 fold change following ETV6 knockout. Shared genes connecting multiple pathways are shown by edges linking the corresponding pathway nodes.

### 3. Effect of ETV6 alterations on murine hematopoiesis and *Igf2bp1* expression

*ETV6::RUNX1* expression is generally associated with loss of expression of the remaining wild-type allele. To directly assess the role of ETV6 mutations and their synergism with IGF2BP1 and *ETV6::RUNX1*, we conducted an in vivo murine bone marrow transplant experiment using enforced retroviral overexpression, as previously described.(27)

At 16 weeks post-transplant, all groups showed similar levels of engraftment, as indicated by CD45.1 positivity (Fig. S2A-B). Lineage analysis of peripheral blood revealed an increase in the B220+ population that was more pronounced in the ΔETS and ΔPNT single-mutant groups (Fig. S2C); this increase was not further augmented by co-expression of IGF2BP1 or *ETV6::RUNX1* (Fig. S2C). The CD11b+ population did not show significant changes (Fig. S2D).

We tracked clonal expansion in the bone marrow using the ratio of double-positive (GFP+ mCherry+) cells to the total number of transduced cells (double-positive ratio). ΔETS overexpression drove clonal expansion, with E6R1 showing a similar trend (Fig. S2E-F), while ΔPNT showed a significant decrease in clonal expansion; the IGF2BP1+ΔETS and E6R1+ΔETS combinations showed a non-significant increase. E6R1 expression was confirmed by RT-qPCR across all overexpression groups (Fig. S2G).

At 16 weeks, complete blood counts showed significant increases in WBC, lymphocyte, and monocyte counts, and in reticulocyte percentage, across the IGF2BP1, ETV6 mutant, and combination groups. There was also a significant decrease in neutrophil count, RBC count, and hemoglobin relative to control. Platelets increased notably in the IGF2BP1+ΔETS group and decreased in the E6R1+ΔETS group (Fig. S3A).

Bone marrow counts increased in the ΔETS mutant and in its combinations with IGF2BP1 or E6R1, consistent with a trend towards increased marrow cellularity and corroborated by clonal expansion within the compartment (Fig. 3A). Spleen weight was significantly increased following ΔETS overexpression and in the E6R1+ΔETS combination (Fig. 3B), suggestive of extramedullary hematopoiesis. Lineage-negative cells and progenitor populations (HSCs: Hematopoietic Stem Cells, LMPPs: Lymphoid-Primed Multipotent Progenitors, and CLPs: Common Lymphoid Progenitors) were increased relative to either transgene alone (Fig. 3C-F; Fig. S4). Similar findings were seen with ΔPNT in combination with E6R1 only, though this mutant did not show the same degree of clonal expansion observed in bone marrow (Fig. 3C-F).

**Fig. 3:**
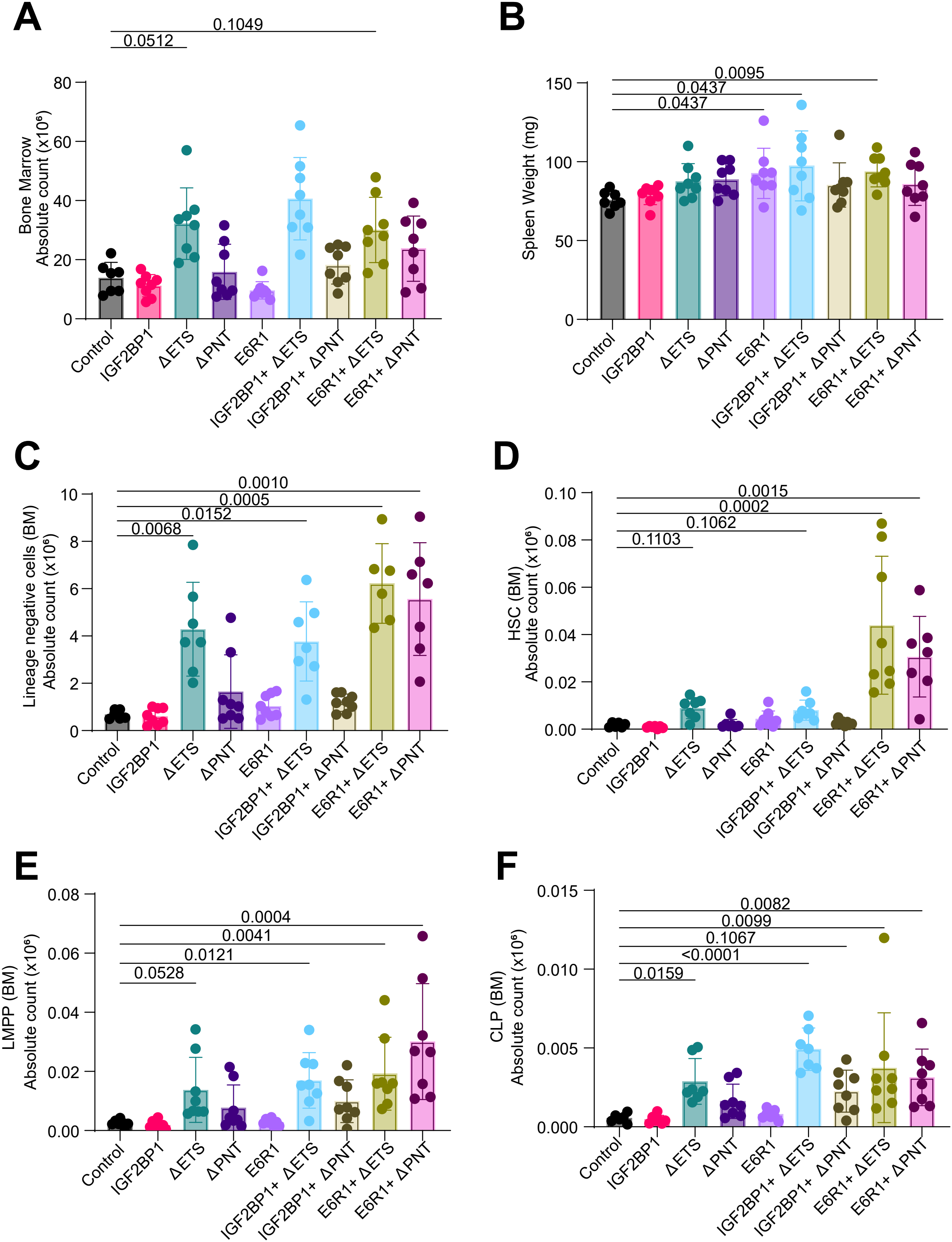
IGF2BP1 and functional loss of ETV6 promote progenitor expansion in the mouse bone marrow. A) Bone marrow cell counts B) Spleen weights in different combinations of ETV6 mutants and IGF2BP1 C)-F), Quantitation of absolute counts of Lineage negative cells, Hematopoietic stem cells, lymphoid-primed multi-potential progenitors, common lymphoid progenitors in the bone marrow of the mice belonging to different groups at 16 weeks after bone marrow transplant (n= 8 in each group; t-test; p * <0.05, ** <0.01, *** <0.005, **** <0.0001).

Bone marrow histology showed increased cellularity in the E6R1 and ΔETS groups and their combination relative to controls, along with a relative expansion of megakaryocytes, which is consistent with compromised hematopoietic output and a shift in lineage allocation, potentially reflecting stress-induced or dysregulated megakaryopoiesis. The ΔETS+IGF2BP1 combination did not show a marked change in overall cellularity but did show increased megakaryocyte numbers. ΔPNT did not show marked differences in any combination, suggesting this mutation alone is insufficient to drive a pathogenic phenotype within this time frame (Fig. S5A-I).

Immunophenotyping of bone marrow showed significant increases in B cell (B220), myeloid cell (CD11b), and T cell (CD3ε, CD4, and CD8) populations specifically in the IGF2BP1+ΔETS combination. The E6R1 group showed significant decreases in B220, CD4, and CD8 populations. CD11b was increased in the ΔETS and E6R1+ΔETS groups (Fig. S3B). In the spleen, CD3ε, CD4, and CD8 populations were increased only in the E6R1 group, while the E6R1+ΔETS combination showed increases in CD11b, CD3ε, and CD8 (Fig. S3B). The IGF2BP1+ΔPNT group showed divergent CD8 population changes, increased in bone marrow, decreased in spleen, while E6R1+ΔPNT showed decreased CD8 in both compartments (Fig. S3B).

The B-cell developmental pathway was also studied using the Hardy fractions, as mentioned previously.(36) In the ΔETS group, we observed an increase in the Pre-Pro-B and Small Pre-B populations, and a trend toward an increase in the Large Pre-B population (Fig. 4A-E). Addition of IGF2BP1 did not further increase these populations. In fact, counts were reduced relative to ΔETS alone but was associated with a trend toward an increase in the Pro-B population. Overall, ΔETS alone or with IGF2BP1 expanded B-cell progenitor populations, an effect not seen in combination with E6R1 (Fig. 4A-E). The IGF2BP1+ΔPNT combination significantly increased only the Pre-Pro-B fraction, with no change from ΔPNT or E6R1 alone. The Transitional Follicular (TFO) and Marginal Zone (MZ) splenic populations were significantly decreased in the ΔETS and ΔPNT groups, respectively, and in their combinations with IGF2BP1; the E6R1+ΔETS combination significantly affected only the MZ population (Fig. S3C). Together with the Hardy fraction data, this suggests the ΔETS mutant and its combinations more prominently affect later stages of B-cell maturation, in both bone marrow and periphery, than ΔPNT or its combinations.

**Fig. 4:**
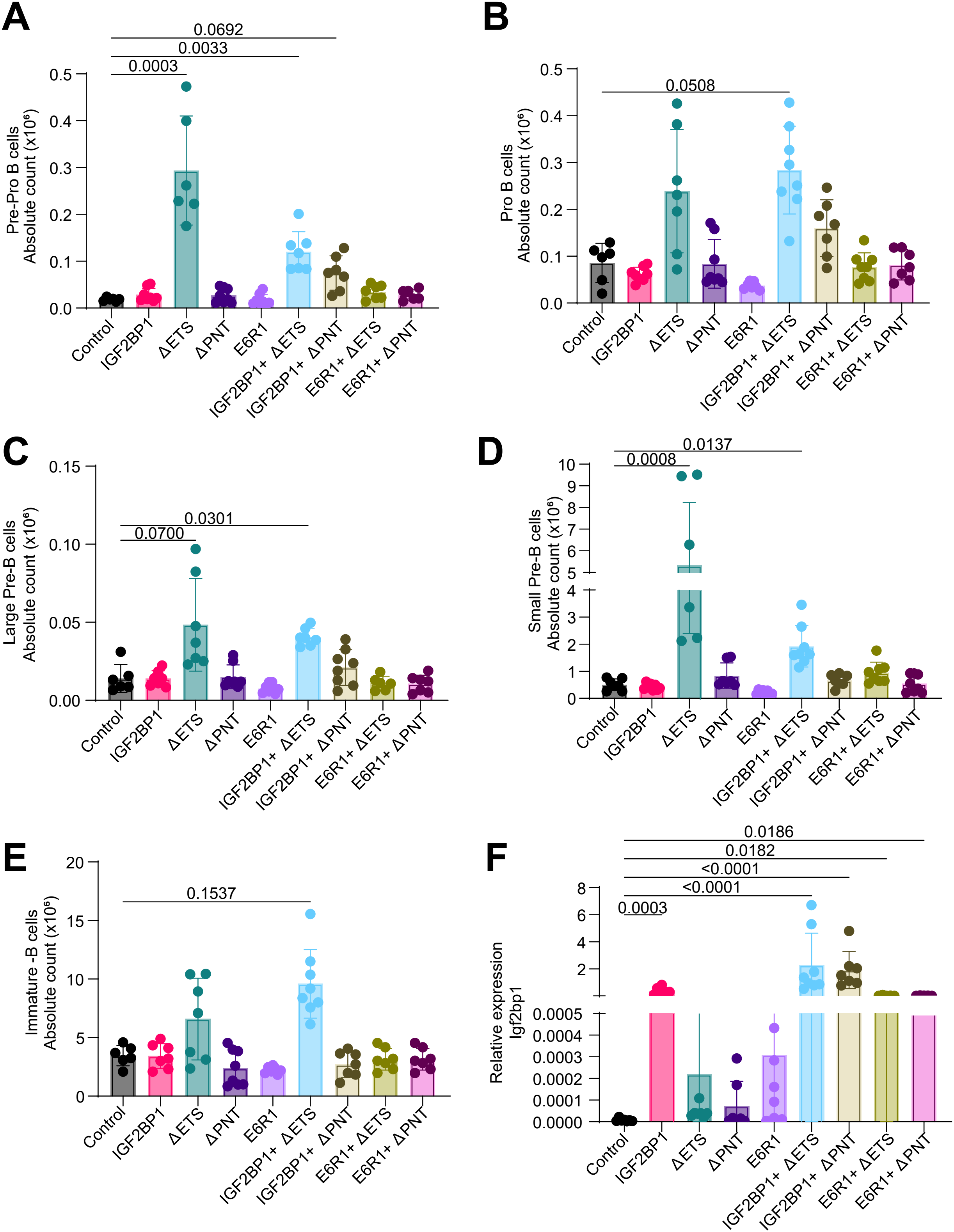
IGF2BP1 and functional loss of ETV6 impact B-cell development in the mouse bone marrow. A)-E) Quantification of absolute counts of the immature B-cell populations (Hardy Fractions). F) RT-qPCR for *Igf2bp1* expression in the bone marrow of the mice belonging to different groups at 16 weeks after bone marrow transplant (t-test; p * <0.05, ** <0.01, *** <0.005, **** <0.0001).

Finally, to determine whether the in vitro regulatory relationship between ETV6 and IGF2BP1 held in vivo, we measured *Igf2bp1* RNA expression in bone marrow from transplanted mice. Consistent with our in vitro findings, ETV6 mutant overexpression was associated with a significant increase in endogenous *Igf2bp1* expression (Fig. 4F), supporting the reciprocal regulatory relationship between ETV6 and IGF2BP1 identified earlier in this study.

## Discussion

ETV6 is a dosage-sensitive transcriptional repressor with essential roles in hematopoietic stem-cell maintenance, lineage specification, and B-cell development.(2,3,5,19,37,38) Germline and somatic loss-of-function alterations in ETV6 are associated with thrombocytopenia, disturbed hematopoiesis, and predisposition to hematological malignancies, particularly B-ALL.(11,15–18,20,23,34,39–43) Modern mechanistic work has shown frameshift and nonsense events impair DNA binding or protein stability, and the central P214 region, where certain variants disrupt nuclear localization.(44) In patient-derived and cell-based studies, ETV6 has been shown to associate with HDAC3 and NCOR2, and pathogenic germline variants can mislocalize this corepressor complex to the cytoplasm.(45) However, the molecular events that connect ETV6 dysfunction to the emergence of a pre-leukemic state remain incompletely understood.

We previously reported that synergism between IGF2BP1 and ETV6::RUNX1 supports B-ALL development.(24) We therefore investigated the potential synergism between ETV6 mutations and IGF2BP1 overexpression in B-ALL pathogenesis. We utilized ClinVar(46) and COSMIC(47), a database of known somatic mutations, to identify recurrent ETV6 mutations annotated in hematological and lymphoid malignancies. In this study, we identify a bidirectional regulatory relationship between ETV6 and the oncofetal RNA-binding protein IGF2BP1 and show that this interaction is associated with proliferative transcriptional programs and altered hematopoiesis in vivo.

Our first major observation is that loss-of-function ETV6 mutants de-repress Igf2bp1 expression. Both the R399S mutant, which affects the ETS DNA-binding domain, and the P214L mutant, located in the central linker region, increased Igf2bp1 expression in murine pre-B cells. The stronger phenotypic effects of R399S are consistent with the critical role of the ETS domain in sequence-specific DNA binding and transcriptional repression. By contrast, P214L may affect nuclear localization, protein interactions, or recruitment of co-repressor complexes rather than directly disrupting the DNA-binding interface. The fact that both variants increased Igf2bp1 suggests that ETV6 may constrain IGF2BP1 expression through more than one functional module. Nevertheless, the differential effects of the two mutants on Clic5 expression and on hematopoietic phenotypes indicate that ETV6 target genes are not uniformly affected by distinct ETV6 alterations.

The epigenetic studies further support a role for ETV6 in maintaining repression at the IGF2BP1 locus. ETV6 knockout in NALM6 cells increased H3K27 acetylation near the first exon of IGF2BP1, consistent with a shift toward a more transcriptionally permissive chromatin state. However, this change was not accompanied by a measurable increase in IGF2BP1 transcript abundance. ETV6 loss may therefore prime the locus for de-repression without being sufficient to induce transcription in these cells. Additional lineage-specific transcription factors, chromatin regulators, or signalling inputs may be required for productive IGF2BP1 expression. This context dependence is also compatible with the high endogenous IGF2BP1 expression observed in Reh cells, which lack wild-type ETV6. Direct ETV6 occupancy at the IGF2BP1 locus was not assessed, and hence the chromatin effect should be interpreted as evidence of an association rather than proof of direct transcriptional repression.

A second important finding is that ETV6 itself is regulated post-transcriptionally by IGF2BP1. IGF2BP1 increased reporter activity mediated by the ETV6 3′UTR, supporting the ETV6 transcript as an IGF2BP1 target. Together with the increase in Igf2bp1 expression following ETV6 mutation, these findings suggest a bidirectional regulatory circuit in which ETV6 restrains IGF2BP1 expression, whereas IGF2BP1 promotes the stability or expression of ETV6 transcripts. One possible physiological interpretation is that IGF2BP1-mediated stabilization of ETV6 contributes to a negative homeostatic feedback mechanism that limits IGF2BP1 abundance. Loss of ETV6 function would interrupt this restraint and permit progressive IGF2BP1 de-repression.

ETV6 loss also produced broad transcriptional reprogramming, with enrichment of MYC, E2F, G2M checkpoint, and mitotic programs and suppression of apoptosis-associated signatures. Although ETV6 and IGF2BP1 perturbations did not generate globally concordant transcriptional profiles, IGF2BP1-bound transcripts were significantly enriched among genes induced after ETV6 loss. This included genes involved in cell-cycle progression and proliferation, such as CCNA2, MKI67, CDKN3, TMPO, NOLC1, and TRA2B. These findings do not establish that IGF2BP1 mediates the full transcriptional response to ETV6 loss. Rather, they indicate that the two regulators converge on a subset of proliferative programs that may provide a permissive state for expansion of abnormal hematopoietic progenitors.

The in vivo studies provide functional support for this model. At 16 weeks, after bone marrow transplantation, hematopoietic output was skewed, with reduced flux through myeloid, erythropoietic, and megakaryocytic lineages in the combination groups, while lymphoid output increased. An increase in the reticulocyte population, alongside decreased RBC counts and hemoglobin levels, suggested the release of immature cells into the peripheral blood, consistent with bone marrow dysfunction. Interestingly, the R399S mutant produced the more prominent phenotype. R399S increased bone marrow cellularity, spleen weight, clonal persistence, stem and lymphoid-primed progenitor populations, and early B-cell precursors. P214L produced a milder and less consistent phenotype, again indicating that different ETV6 lesions are not functionally equivalent. Co-expression of IGF2BP1 accentuated several effects of the ETV6 mutants, particularly within progenitor and lineage compartments. We also observed a significant increase in endogenous Igf2bp1 expression in the R399S and a non-significant increase in the P214L group. We speculate that a gradual rise in IGF2BP1 levels, together with additional mutations acquired during a period of clinical dormancy, may be needed to produce a pre-leukemic phenotype consistent with the comparatively slow proliferation of the ETV6::RUNX1 and R399S mutants. The reciprocal feedback loop between ETV6 and IGF2BP1 may confer a competitive advantage to the pre-leukemic clone within the bone marrow niche once a threshold of IGF2BP1 expression is reached, though this model of clonal outcompetition has not been directly tested here. These results support cooperation between ETV6 dysfunction and IGF2BP1 dysregulation during early leukemic evolution. At the same time, IGF2BP1 did not uniformly enhance every B-cell population, and the combination groups did not produce overt leukemia within the duration of the experiment. The data are therefore most consistent with a pre-leukemic hematopoietic expansion phenotype rather than complete malignant transformation. Additionally, the expansion of megakaryocytes also indicates lineage skewing of hematopoietic progenitors and contribution to bone marrow niche remodelling, a feature commonly associated with myeloproliferative or pre-leukemic states. An increased number of megakaryocytes in the bone marrow may also suggest enhanced thrombopoietic activity, potentially reflecting a compensatory response to altered platelet homeostasis or systemic stress. This is consistent with reports in which ETV6 mutations have been shown to contribute to thrombocytopenia, both familial and acquired, and to a predisposition to leukemia.(11,16,19,20,23,34,39,42,42,48–50)

The distinct behaviour of R399S, P214L, and ETV6::RUNX1 is also informative. R399S partially resembled ETV6::RUNX1 in its effects on progenitor expansion, but the fusion produced phenotypes not reproduced by the point mutant, consistent with ETV6::RUNX1 having gain-of-function properties beyond simple loss of wild-type ETV6 activity. Similarly, the absence of consistent additivity between ETV6::RUNX1 and the mutants suggests that these lesions may converge on overlapping developmental programs rather than functioning as independent proliferative drivers. This may be relevant to the long latency and incomplete penetrance associated with germline ETV6 variants, where additional transcriptional, inflammatory, or microenvironmental events are likely required for progression to overt leukemia. To date, mouse models of ETV6 mutations have primarily addressed thrombocytopenia. To our knowledge, this is the first model used to study the pre-leukemic hematopoietic consequences of ETV6 mutations relevant to B-ALL. Our results demonstrate a contribution of ETV6 mutations to altered B-cell development and maturation, with a selective requirement for IGF2BP1 in producing a more pronounced phenotype than the mutants alone. This was most evident in the committed progenitors, and this pattern may help explain why patients harbouring ETV6 mutations show a predisposition to B-ALL that often manifests later in life.

Several limitations should be acknowledged. The in vivo analysis was restricted to a single 16-week time point, without longitudinal survival assessment, serial transplantation, or demonstration of overt leukemia. The epigenetic data do not establish direct occupancy of ETV6 at the IGF2BP1 locus, and the causal requirement for IGF2BP1 in maintaining the transcriptional and hematopoietic consequences of ETV6 loss was not tested through genetic rescue or depletion. In addition, the structural analyses are predictive and do not establish the biochemical consequences of the individual substitutions. Future studies using direct ETV6 chromatin profiling, IGF2BP1 loss-of-function rescue, and longer-term models will be required to define how this regulatory circuit contributes to leukemia initiation.

## Conclusion

Our findings identify IGF2BP1 as a previously unrecognized component of the molecular response to ETV6 dysfunction. ETV6 loss-of-function alterations promote IGF2BP1 de-repression, while IGF2BP1 regulates the ETV6 transcript through its 3′UTR. Their convergence on proliferative transcriptional programs and their cooperative effects on progenitor and B-cell expansion support a model in which disruption of the ETV6–IGF2BP1 regulatory axis contributes to the establishment of a pre-leukemic state in B-ALL (Fig. 5).

**Fig. 5:** Proposed model of reciprocal ETV-IGF2BP1 regulatory circuit driving pre-leukemic hematopoiesis. Loss-of-function mutations in ETV6 relieve transcriptional repression of IGF2BP1. ETV6 represses IGF2BP1 transcription, while IGF2BP1 post-transcriptionally stabilizes ETV6 mRNA through interactions with its 3’-UTR, forming a bidirectional regulatory circuit. Disruption of this circuit in mutant ETV6 ± IGF2BP1 mice induces coordinated hematopoietic alterations that promote expansion of immature lymphoid progenitors and establish a pre-leukemic state that predispose to B-cell acute lymphoblastic leukemia (B-ALL).

## Acknowledgments

We thank members of the Rao lab for vibrant discussions about this work. We would like to thank Dr. Anthony Ford, ICR London, for the kind gift (pcDNA3.1-TEL-AML1 plasmid). The pHAGE6 vector was a kind gift from Dr Alejandro B. Balazs, Ragon Institute, MIT, MGH, and Harvard. The pLKO5.sgRNA.EFS.tRFP was a gift from Dr Benjamin Ebert (Addgene plasmid # 57823). Flow cytometry was performed in the UCLA JCCC and Center for AIDS Research Flow Cytometry Core Facility that is supported by National Institutes of Health awards AI-28697, and award number P30CA016042, the JCCC, the UCLA AIDS Institute, and the David Geffen School of Medicine at UCLA.

## Author Contributions

JKP, GS, TMT, AKJ and TL carried out the molecular biology and animal experiments and analyzed the data. RB and RSK performed the molecular biology experiments, processing, and data analysis. Histopathology and data analysis was done by DSR. DSR participated in the design of the study. GS and JKP wrote the manuscript with inputs from all the other authors. JKP conceived the study. All authors reviewed and edited the manuscript. They also provided critical feedback and helped in shaping the research and manuscript.

## Ethics Declarations

### Ethics Approval and consent to participate

All mouse experimental procedures were conducted with the approval of the UCLA Chancellor’s Animal Research Committee (ARC); protocol number ARC-210-101. The study does not involve human participants, and consent to participate is not applicable. The study was reviewed and approved by the Institutional Ethics Committee of All India Institute of Medical Sciences (Ref. No.: IECPG-176/23.08.2017 dated 24.08.2017).

## Resource Availability

Materials availability:

All unique/stable reagents generated in this study are available from the lead contact upon completion of a materials transfer agreement.

## Data availability statement

The raw data of ETV6 knockout RNA-seq obtained in this study have been deposited with links to BioProject accession number BioProject PRJNA1492858 in the NCBI BioProject database (https://www.ncbi.nlm.nih.gov/bioproject/).

## Conflict Of Interest Disclosures

DSR has served as a consultant to AbbVie, a pharmaceutical company that develops and markets drugs for hematologic disorders. All other authors declare no potential conflict of interest.

**Supplementary Figure 1:** A) Domain structure of ETV6 with marked mutations in the central and ETS domains. B) Alphafold3-based overlap of P214L (left, cyan: mutation marked in red) and R399S (right, magenta: mutation marked in blue) mutations with the wild-type ETV6 (green; residues marked in yellow) model and their visualization in PyMol. C) Phenotypic characterization of ETV6 mutations identified from the COSMIC database using the PolyPhen tool. D) Western blots depicting overexpression of WT and ETV6 mutants in 7OZ/3.

**Supplementary Figure 2:** Quantitation of percentages of post-16 weeks after bone marrow transplant in the PB A-B) CD45.1+ population C) B220+, D) CD11b+ population of the mice belonging to different groups at 16 weeks after bone marrow transplant. E) Clonal expansion as measured by the double-positive ratio in the bone marrow of the mice belonging to different groups at 16 weeks after bone marrow transplant. F) Representative flow dot plots depicting changes in double-positive population (mCherry+GFP+) as a marker for clonal expansion. G) RT-qPCR for ETV6-RUNX1 expression in the bone marrow of the mice belonging to different groups at 16 weeks after bone marrow transplant (t-test; p * <0.05, ** <0.01, *** <0.005, **** <0.0001).

**Supplementary Figure 3:** Changes in the absolute counts of A) CBC profiling, B) Bone marrow and splenic lineage populations, C) Splenic mature resident B-cell populations in the bone marrow of the mice belonging to different groups at 16 weeks after bone marrow transplant (t-test; p * <0.05, ** <0.01, *** <0.005, **** <0.0001).

**Supplementary Figure 4:** Representative flow dot plots for Fig 3 & 4 for bone marrow transplant

**Supplementary Figure 5:** Histology images of the bone marrow of the mice belonging to different groups at 16 weeks after bone marrow transplant.

**Supplementary Tables 1: List of primers used in this study**

**Supplementary Tables 2: A. Surface markers for hematopoietic progenitors, B. Hardy fractions Surface markers**

**Supplementary Tables 3: List of antibodies used in flowcytometry**

