## Supplementary Figures for "ETV6 loss-of-function alterations regulate IGF2BP1 expression and drive a pre-leukemic phenotype in pediatric B-ALL"

### FIGURE S1

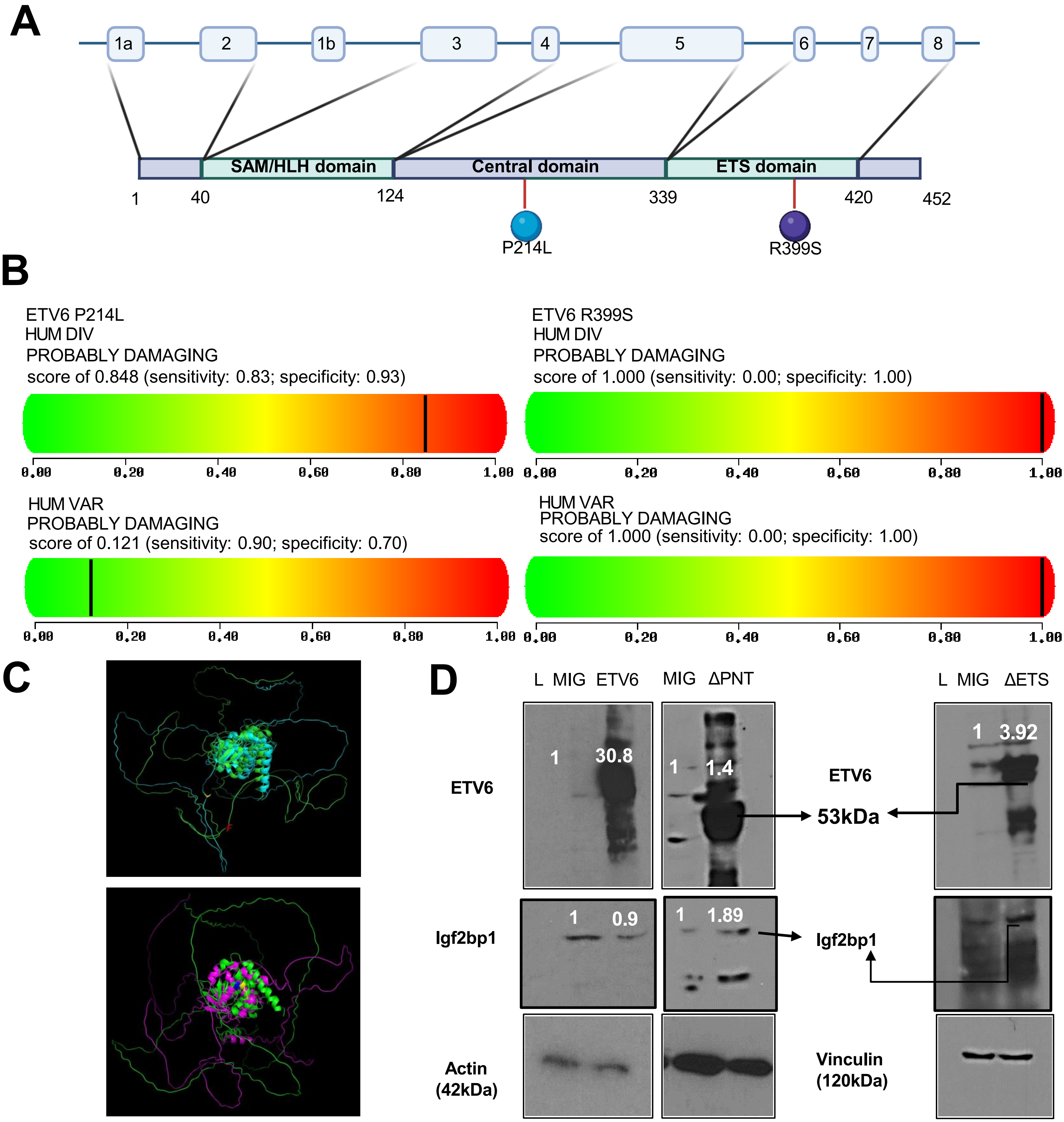



**Fig. S1.** A) Domain structure of ETV6 with marked mutations in the central and ETS domains. B) Alphafold3-based overlap of P214L (left, cyan: mutation marked in red) and R399S (right, magenta: mutation marked in blue) mutations with the wild-type ETV6 (green; residues marked in yellow) model and their visualization in PyMol. C) Phenotypic characterization of ETV6 mutations identified from the COSMIC database using the PolyPhen tool. D) Western blots depicting overexpression of WT and ETV6 mutants in 7OZ/3.

### FIGURE S2

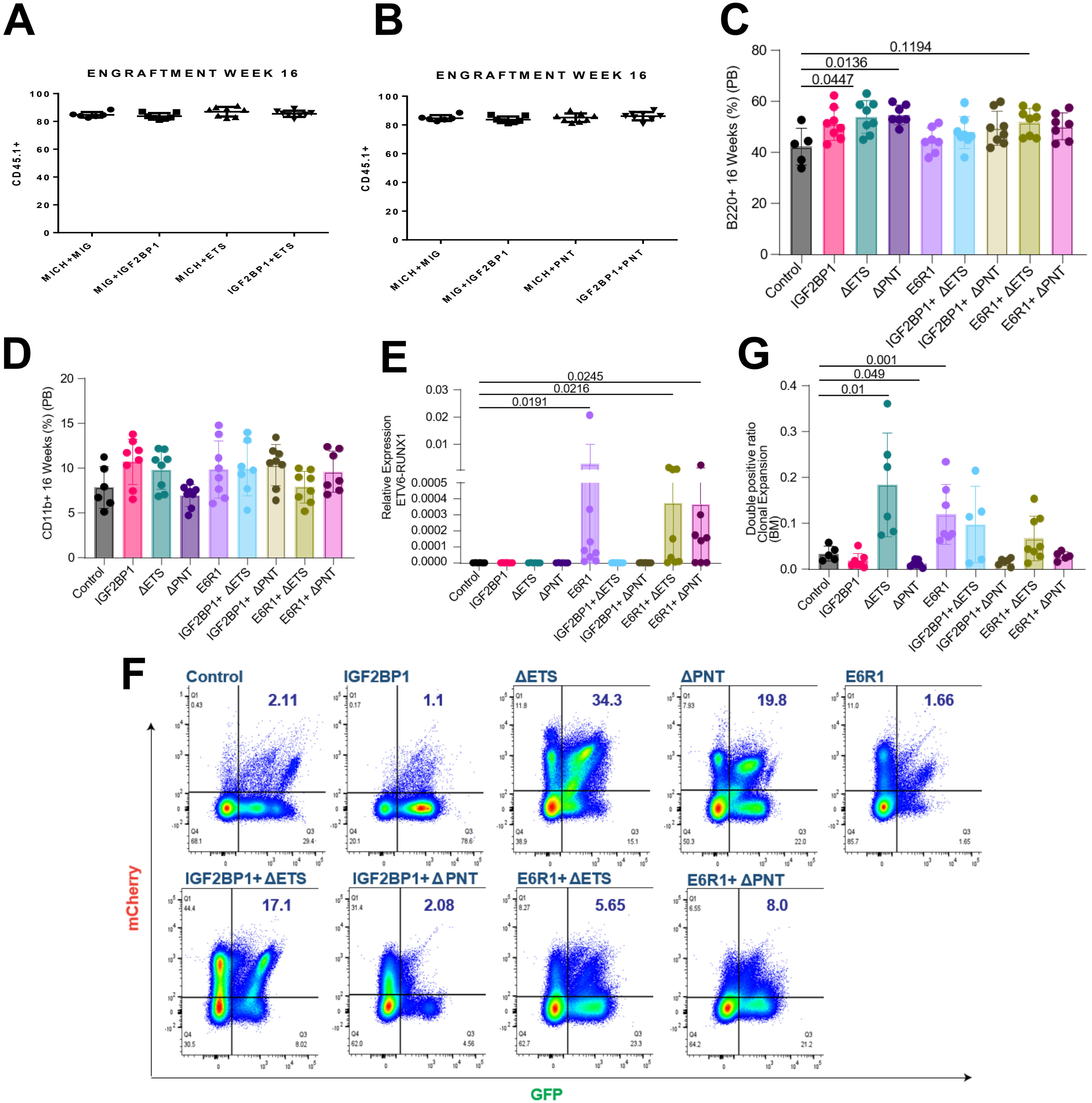



**Fig S2.** Quantitation of percentages of post-16 weeks after bone marrow transplant in the PB A-B) CD45.1+ population C) B220+, D) CD11b+ population of the mice belonging to different groups at 16 weeks after bone marrow transplant. E) Clonal expansion as measured by the double-positive ratio in the bone marrow of the mice belonging to different groups at 16 weeks after bone marrow transplant. F) Representative flow dot plots depicting changes in double-positive population (mCherry+GFP+) as a marker for clonal expansion. G) RT-qPCR for *ETV6-RUNX1* expression in the bone marrow of the mice belonging to different groups at 16 weeks after bone marrow transplant (t-test; p * <0.05, ** <0.01, *** <0.005, **** <0.0001).

### FIGURE S3

## A

| Parameters | Control | IGF2BP1 | ΔETS | ΔPNT | E6R1 | IGF2BP1+ΔETS | IGF2BP1+ΔPNT | E6R1+ΔETS | E6R1+ΔPNT |
|---|---|---|---|---|---|---|---|---|---|
| WBC ($10^3$ cells/µL) | | ** | ** | ** | * | ** | ** | ns | ns |
| Lymphocyte ($10^3$ cells/µL) | | ** | ** | ** | ns | ** | ** | ns | ns |
| Monocyte ($10^3$ cells/µL) | | ** | ns | ** | ns | ** | * | ns | ns |
| Reticulocyte % | | ns | ** | *** | ns | * | * | *** | *** |
| Neutrophil ($10^3$ cells/µL) | | ns | ns | ** | ns | ** | ** | *** | ** |
| RBC ($10^6$ cells/µL) | | ns | * | * | ns | * | * | ** | *** |
| Hb (g/L) | | * | *** | ns | ns | ** | ns | ** | ** |
| Platelets ($10^3$ cells/µL) | | ns | ns | ns | ns | ** | ns | ** | ns |
| UP | | | | | | | | | |
| DOWN | | | | | | | | | |

## B

| Population | Control | IGF2BP1 | ΔETS | ΔPNT | E6R1 | IGF2BP1+ΔETS | IGF2BP1+ΔPNT | E6R1+ΔETS | E6R1+ΔPNT |
|---|---|---|---|---|---|---|---|---|---|
| Bone Marrow: B220+ | | ns | ns | ns | ** | ** | ns | ns | ns |
| Bone Marrow: CD11b+ | | ns | ** | ns | ns | ** | ns | ** | ns |
| Bone Marrow: CD3ε | | ns | ns | ns | ns | *** | ns | *** | ns |
| Bone Marrow: CD4+ | | ns | ns | ns | ** | ** | ns | ns | ns |
| Bone Marrow: CD8+ | | ns | ns | ns | ** | ** | * | ** | * |
| Spleen: B220+ | | ns | ns | ns | ns | ns | ns | ns | ns |
| Spleen: CD11b+ | | ns | ns | ns | ns | ns | ns | ns | ns |
| Spleen: CD3ε | | ns | ns | ns | * | ns | ns | ns | ns |
| Spleen: CD4+ | | ns | ns | ns | * | ns | ns | ns | ns |
| Spleen: CD8+ | | ns | ns | ns | * | ns | ** | ns | *** |
| UP | | | | | | | | | |
| DOWN | | | | | | | | | |

## C

| Population | Control | IGF2BP1 | ΔETS | ΔPNT | E6R1 | IGF2BP1+ΔETS | IGF2BP1+ΔPNT | E6R1+ΔETS | E6R1+ΔPNT |
|---|---|---|---|---|---|---|---|---|---|
| Transitional Follicular (TFO) | | ns | * | ns | ns | * | * | ns | ns |
| Marginal Zone (MZ) | | ns | ns | ** | ns | ** | ** | * | ns |
| DOWN | | | | | | | | | |

**Fig S3.** Changes in the absolute counts of A) CBC profiling, B) Bone marrow and splenic lineage populations, C) Splenic mature resident B-cell populations in the bone marrow of the mice belonging to different groups at 16 weeks after bone marrow transplant (t-test; p * <0.05, ** <0.01, *** <0.005, **** <0.0001).

### FIGURE S4

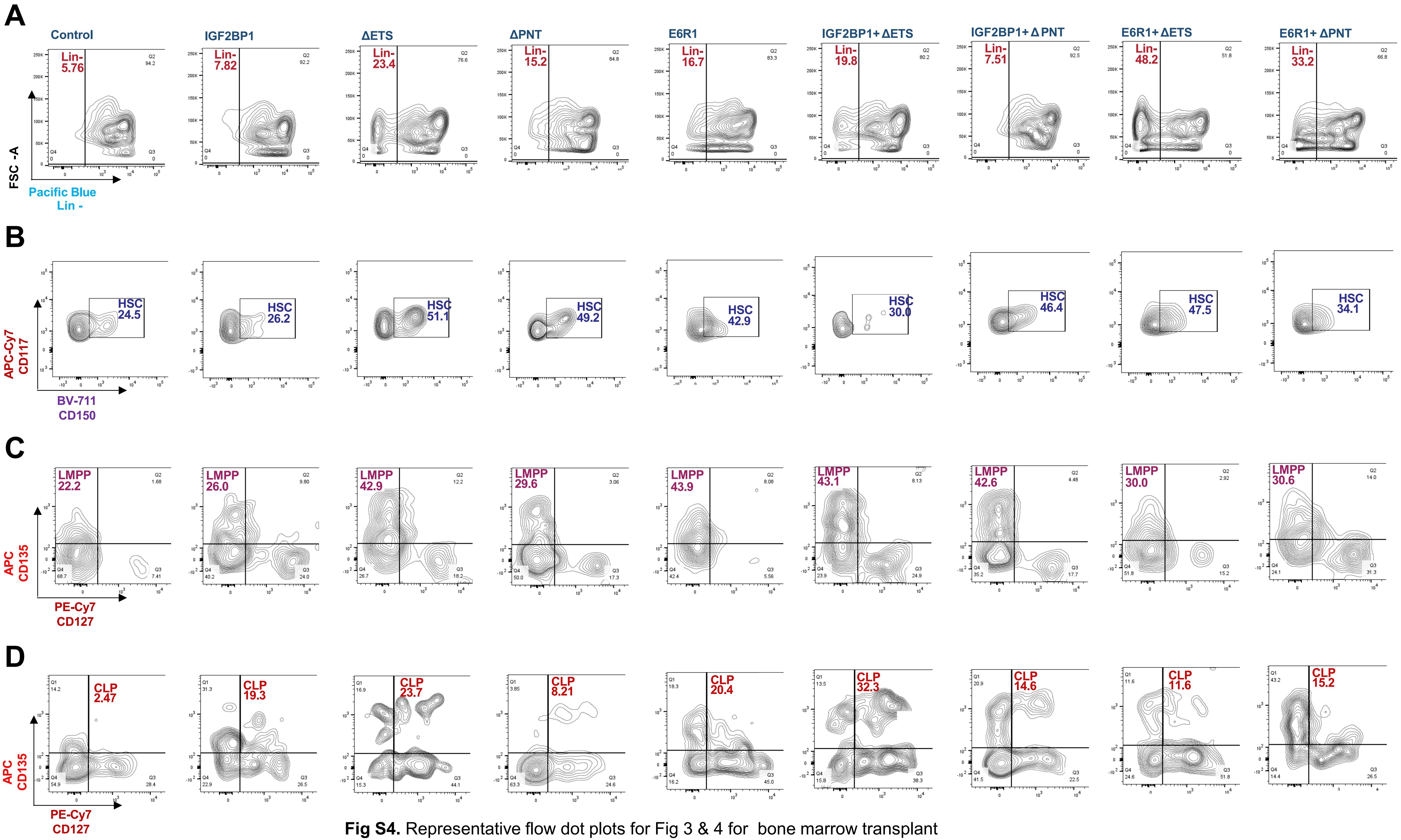


**Fig S4.** Representative flow dot plots for Fig 3 & 4 for bone marrow transplant

### FIGURE S5

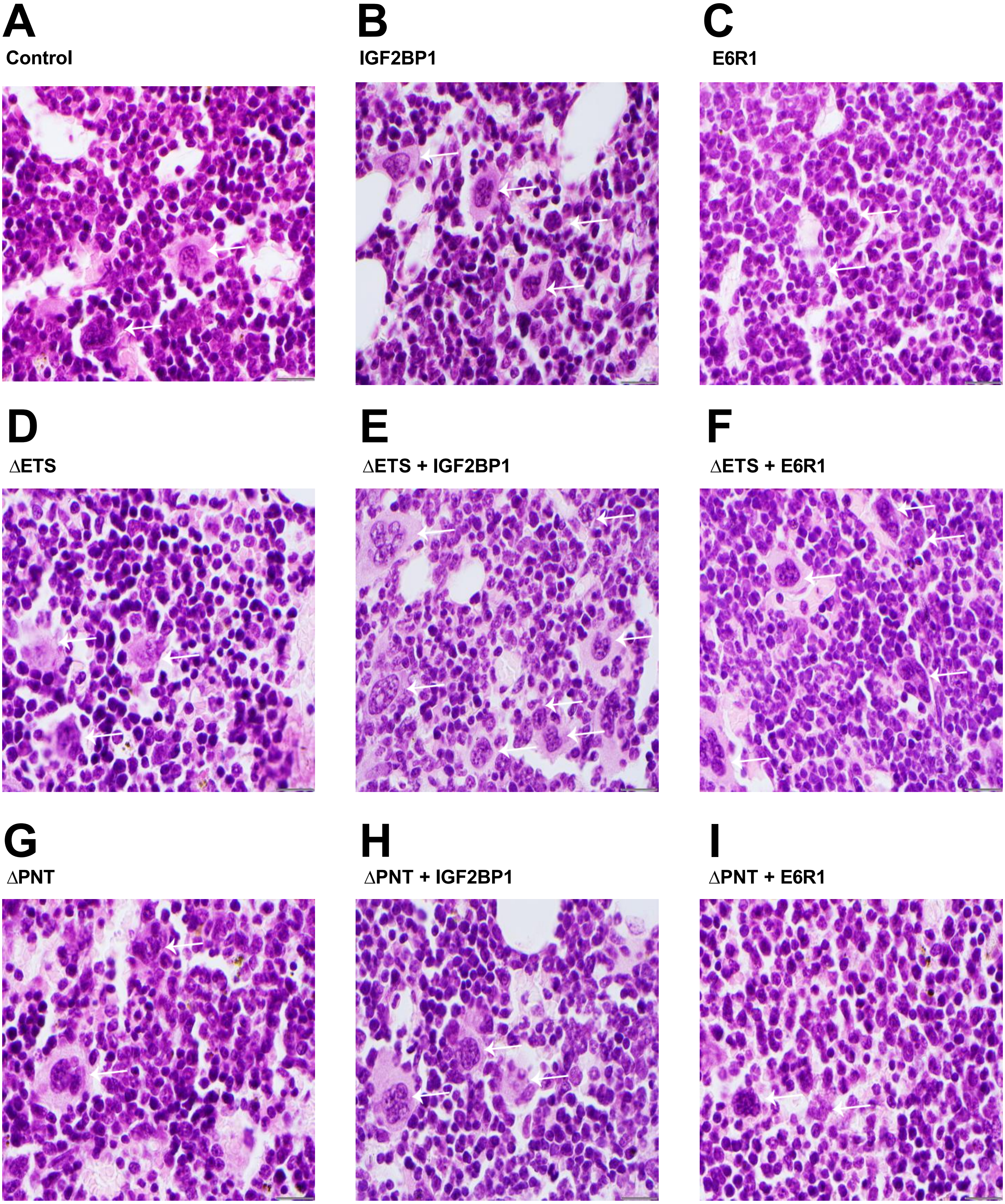



**Fig S5.** Histology images of the bone marrow of the mice belonging to different groups at 16 weeks after bone marrow transplant.
