## Supplementary Tables for "ETV6 loss-of-function alterations regulate IGF2BP1 expression and drive a pre-leukemic phenotype in pediatric B-ALL"

### Table S1. List of primers used in this study

| Gene amplified | Primers used | Sequence (5’-3’) |
| --- | --- | --- |
| *IGF2BP1* | IGF2BP1 F<br>IGF2BP1 R | 5' TTA CTG GGG CTG CTC CCT AT 3'<br>5' TTC GGG TGG TGC AAT CTT GA 3' |
| *ETV6::RUNX1* | ETV6-A F<br>RUNX1-B R | 5' TGC ACC CTC TGA TCC TGA AC 3'<br>5' AAC GCC TCG CTC ATC TTG C 3' |
| *RNA Polymerase II* | POL2A F<br>POL2A R | 5' CAT CAA GAG AGT CCA GTT CGG 3'<br>5' CCC TCA GTC GTC TCT GGG TA 3' |
| *ETV6* | *ETV6 F*<br>*ETV6 R* | *5’ CCA CCA TTG AAC TGT TGC AC 3'*<br>*5’CTG GTG GTT GTT CTC CTG GT 3’* |
| *ETV6*<br>(RIP Primer) | ETV6 5’ UTR F<br>ETV6 5’ UTR R | 5' GGG AGA GAT GCT GGA AGA AA 3'<br>5' GCT ACA CTG AGC AGG AGT CTC A 3' |
| *LIMS2*<br>(RIP Primer) | LIMS2 3’ UTR F<br>LIMS2 3’ UTR R | 5' CAC CTC CAA TCC CTC ACC AC 3'<br>5' CCT GGA GGT GGG AAC AAG TC 3' |
| *MYC*<br>(RIP Primer) | MYC CDS F<br>MYC CDS R | 5' CAT CAG CAC AAC TAC GCA GC 3'<br>5' TCG TTT CCG CAA CAA GTC CT 3' |
| *ACTB*<br>(RIP Primer) | ACTB 3’ UTR F<br>ACTB 3’ UTR R | 5' ACC TAA CTT GCG CAG AAA ACA 3'<br>5' GCA ATC AAA GTC CTC GGC CA 3' |
| *PPIA* | PPIA F<br>PPIA R | 5' CAC CGT GTT CTT CGA CAT TG 3'<br>5' TTC TGC TGT CTT TGG GAC CT 3' |
| *Igf2bp1* | mIGF2BP1 F<br>mIGF2BP1 R | 5’ GAG AAC TGT GAG CAA GTG AAC AC 3’<br>5’ ATG TAG GAG ACC TTC AGG GCA T 3’ |
| *L32* | mL32 F<br>mL32 R | 5’ AAG CGA AAC TGG CGG AAA C 3’<br>5’ TAA CCG ATG TTG GGC ATC AG 3’ |
| *Gapdh* | mGAPDH F<br>mGAPDH R | 5' CGA CTT CAA CAG CAA CTC CCA CTC TTC C 3'<br>5' TGG GTG GTC CAG GGT TTC TTA CTC CTT 3' |

#### Table S2. Surface markers for hematopoietic progenitors

| Full definition | Abbreviation | Marker Profile |
| --- | --- | --- |
| Hematopoietic Stem Cell | HSC | $Lin^{-}$, c-Kit $^{high}$, Sca-$1^{high}$, $CD150^{+}$ |
| Lymphoid-primed Multipotent Progenitors | LMPP | $Lin^{-}$, c-Kit $^{high}$, Sca-$1^{high}$, $Flt3^{+}$, IL-$7R\alpha^{-}$ |
| Common Lymphoid Progenitor | CLP | $Lin^{-}$, c-Kit $^{low}$, Sca-$1^{low}$, $Flt3^{+}$, IL-$7R\alpha^{+}$ |
| Megakaryocyte/Erythroid Progenitor | MEP | $Lin^{-}$, c-Kit $^{high}$, Sca-$1^{-}$, $CD34^{low}$, CD16/$CD32^{low}$ |
| Common Myeloid Progenitor | CMP | $Lin^{-}$, c-Kit $^{high}$, Sca-$1^{-}$, $CD34^{high}$, CD16/$CD32^{low}$ |
| Granulocyte/Monocyte Progenitor | GMP | $Lin^{-}$, c-Kit $^{high}$, Sca-$1^{-}$, $CD34^{high}$, CD16/$32^{high}$ |

#### Hardy fractions Surface markers

| Fraction | Subset | Marker Profile |
| --- | --- | --- |
| A | Pre-Pro-B | $B220^{+}$, $IgM^{-}$, $CD43^{+}$, $CD24^{-}$, $Ly51^{-}$ |
| B | Pro-B | $B220^{+}$, $IgM^{-}$, $CD43^{+}$, $CD24^{+}$, $Ly51^{-}$ |
| C | Pro-B/ Large Pre-B | $B220^{+}$, $IgM^{-}$, $CD43^{+}$, $CD24^{+}$, $Ly51^{+}$ |
| D | Small Pre-B | $B220^{+}$, $CD43^{-}$, $IgM^{-}$ |
| E | Immature B | $B220^{+}$, $CD43^{-}$, $IgM^{+}$ |

**Table S3. List of antibodies used in flowcytometry**

| Lineage | HSC LMPP CLP | Hardy Fractions |
| --- | --- | --- |
| APC CD3e | CD127-PE-Cy7 | IgM-BV711 |
| PerCP-Cy5.5 B220 | Ly6A/Sca1-PerCP-Cy5.5 | B220-PerCP Cy5.5 |
| PE-Cy7 CD11b | CD117 (c-kit)-APC-Cy7 | CD24-PE-Cy7 |
| APC-Cy7 CD45.1 | CD150-BV711 | CD43-APC |
| | CD135 (Flt3)-APC | Ly51-Biotin |
| | Biotin-CD8 | Streptavidin-eFluor-450 |
| | Biotin-CD4 | **Spleen Fractions** |
| | Biotin-B220 | IgM-BV711 |
| | Biotin-TCRβ | CD93-APC |
| | Biotin-TCRγδ | CD23-PE-Cy7 |
| | Biotin-NK1.1 | CD21-APC-Cy7 |
| | Biotin-IgM | B220-PerCP-Cy5.5 |
| | Biotin-Gr1 | |
| | Biotin-Ter119 | |
| | Streptavidin-eFluor-450 | |
